# ATX1 and SDG8 coordinate contrasting transcriptome–metabolome responses to RNA virus infection in *Arabidopsis thaliana*

**DOI:** 10.64898/2026.12.28.777072

**Authors:** Mónica Bustos, Miriam Caballero-Cerveró, Jinping Cheng, German Martinez, Régis Lopes-Corrêa

## Abstract

Plant viruses cause substantial agricultural losses, yet how chromatin regulation shapes antiviral transcriptional and metabolic responses remains poorly understood. Histone modifications such as H3K4 monomethylation (H3K4m1) and H3K36 trimethylation (H3K36m3) have emerged as important regulators of stress responses, but their roles during virus infection are largely unknown. Using *Arabidopsis thaliana* and turnip mosaic virus as a model system, we integrated chromatin, transcriptomic, small RNA, and metabolomic analyses to investigate the functions of the ARABIDOPSIS HOMOLOG OF TRITHORAX 1 (ATX1)-associated H3K4m1 and SET DOMAIN GROUP 8 (SDG8)-associated H3K36m3 pathways. Despite their mechanistic connection, these chromatin marks coordinated distinct and complementary antiviral programs. H3K4m1 was primarily associated with stress and immune signaling, hormone responses, glucosinolate metabolism, and detoxification pathways. In contrast, H3K36m3 was more strongly linked to canonical immune activation and included key components of antiviral RNA silencing. Loss of ATX1 redirected infection responses toward flavonoid and detoxification-related metabolism, whereas loss of SDG8 resulted in broad repression of immune and secondary-metabolic transcriptional programs. Remarkably, many defense-associated metabolites remained elevated in H3K36m3-deficient plants despite coordinated chromatin and transcriptional repression of their corresponding pathways, revealing transcriptome-metabolome divergence. This molecular phenotype was associated with a tolerance-like response characterized by reduced symptoms without reduced viral accumulation. Finally, pharmacological inhibition of phenylalanine ammonia-lyase demonstrated that PAL-dependent metabolism contributes to symptom buffering during infection. These findings together reveal distinct epigenetic mechanisms that coordinate antiviral defense, metabolic reprogramming, and disease tolerance.

## Introduction

Plant viruses cause major losses in agricultural crops worldwide, reducing both yield and product quality. Infected plants often experience substantial fitness costs, including physiological, metabolic, and reproductive trade-offs associated with virus infection (Tatineni and Hein, 2023). These detrimental effects can arise from multiple sources, including the activity of viral symptom determinants, host resource reallocation that supports viral replication and spread, and immune responses that impose significant costs on plant growth and development (Gao and Lozano-Durán, 2025).

RNA silencing is one of the most important defense mechanisms employed against plant viruses (Lopez-Gomollon and Baulcombe, 2022). In this process, viral double-stranded RNA (dsRNA) molecules or hairpin-like RNA structures generated during infection are recognized by host DICER-LIKE (DCL) proteins and processed into small interfering RNAs (siRNAs). These siRNAs are incorporated into RNA-induced silencing complexes (RISCs), where they guide ARGONAUTE (AGO) proteins to promote sequence-specific targeting of viral RNAs (Carbonell and Carrington, 2015). RNA silencing can be further amplified through the action of RNA-DEPENDENT RNA POLYMERASE (RDR) proteins, which synthesize new dsRNA molecules using targeted RNAs as templates to generate abundant pools of virus-derived secondary siRNAs.

It is becoming increasingly clear that RNA silencing responses are part of a complex network of immune mechanisms that includes physical and chemical barriers, as well as inducible responses (Chi et al., 2026). Pathogen perception activates signaling pathways that promote defense-gene expression, phytohormone production, structural reinforcement, and antimicrobial compound synthesis (Ngou et al., 2022). These interactions may eventually activate cell death-like hypersensitivity responses to prevent pathogen spread, as well as a salicylic acid (SA)-dependent process known as systemic acquired resistance (SAR) (Conrath, 2025). Extensive metabolic reprogramming is necessary for these responses, including the production of specialized metabolites and the reallocation of resources from growth to defense. Antiviral immunity thus goes beyond RNA silencing and encompasses a broad reprogramming of host defense pathways. Because excessive defense activation can lead to symptoms and fitness costs, effective antiviral responses rely on mechanisms that balance immune activation with growth and metabolic homeostasis. Epigenetic regulation has emerged as an important mechanism controlling the expression of defense-related genes and shaping plant immune responses (Hannan Parker et al., 2022).

Eukaryotic cells can dynamically change the accessibility of chromatin to regulatory proteins in response to developmental and environmental cues. Such changes are mediated by removable chemical modifications on DNA or histone proteins, affecting interactions between nucleosomes and leading to dynamic chromatin remodeling processes. Among plant epigenetic pathways, the RNA-directed DNA methylation (RdDM) provides one of the best documented cases of epigenetics in regulating immunity-related genes. Similar to antiviral RNA silencing mechanisms, RdDM promotes DNA methylation by using siRNAs, often derived from transposons (Xie et al., 2025a). Plants lacking certain RdDM components have been demonstrated to be more susceptible to different RNA viruses (Diezma-Navas et al., 2019; Corrêa et al., 2020; Zhang et al., 2020a; Xie et al., 2025b; Annacondia et al., 2026). In contrast to DNA methylation, histone modifications are often associated with rapid and dynamic changes in gene expression, allowing plants to adjust developmental and stress-response programs in response to environmental fluctuations. These modifications are typically deposited on exposed histone tails and can affect chromatin accessibility and transcriptional activity. Histone modifications are frequently associated with defense priming and memory effects, suggesting that chromatin remodeling may contribute to balancing growth and defense during pathogen attack (Kang et al., 2022).

Recently, histone modifications induced by methyltransferases such as ARABIDOPSIS HOMOLOG OF TRITHORAX 1 (ATX1) and SET DOMAIN GROUP 8 (SDG8) have emerged as important stress response regulators. ATX1 functions in the conserved COMPASS-like complex and has long been linked to trimethylation of histone H3 lysine 4 (H3K4m3), a well-known activation mark. In arabidopsis (*Arabidopsis thaliana*), it has been demonstrated, however, that this mark is more associated with the ARABIDOPSIS TRITHORAX RELATED 3 (ATXR3) (Guo et al., 2010; Berr et al., 2010b). ATX1, along with ATX2 and ATXR7, has recently been linked to monomethylation of this histone residue (H3K4m1) on a genomic scale (Oya et al., 2022). Most functional studies of ATX1 have focused on developmental processes and abiotic stress responses, but its role in plant immunity, particularly antiviral immunity, has received less attention (Chung et al., 2022; Haider and Farrona, 2024). However, available evidence suggests that ATX1 also regulates the expression of defense-related genes (Alvarez-Venegas et al., 2007; Ding et al., 2011). The majority of these investigations focused on its relationship with H3K4 trimethylation. Despite increasing interest in H3K4m1 as a regulatory chromatin mark, genome-wide analyses of its dynamics during plant-pathogen interactions remain limited.

The SDG8 protein has been shown to be one of the main promoters of the activation histone mark H3K36m3 in arabidopsis. Early evidence suggested that SDG8 is highly involved in developmental progress and in the response against fungi and bacterial pathogens. Under pathogen infection, it’s necessary for the proper expression and mark deposition in many defense-response genes (Berr et al., 2010a; Palma et al., 2010; De-La-Peña et al., 2012; Li et al., 2015; Lee et al., 2016; Zhang et al., 2020b). Interestingly, SDG8 has been shown to be a H3K4m1 reader, promoting the establishment of H3K36m3 marks in these loci (Liu and Huang, 2018; Wu et al., 2026). Nevertheless, it remains unclear whether ATX1- and SDG8-dependent chromatin regulation drives similar or distinct antiviral strategies or how these regulators influence the relationship between transcriptional responses and metabolic outputs during virus infection.

Here we explored the roles of ATX1 and SDG8 during turnip mosaic virus (TuMV, *Potyvirus rapae*) infection in arabidopsis. By combining chromatin immunoprecipitation sequencing (ChIP-seq), transcriptomic, metabolomic, small-RNA, and physiological approaches, we found that both proteins were required for mounting proper antiviral responses, but with contrasting relationships between chromatin remodeling, transcriptional regulation, and metabolic outputs.

## Materials and methods

### Plant material and growth conditions

*A. thaliana* (L.) Heynh. plants of the Col-0 accession and the epigenetic mutant lines *atx1* (SALK_140755) and *sdg8* (SALK_026442) were obtained from the Nottingham Arabidopsis Stock Centre. Plants were grown under long-day conditions with a 16 h light/8 h dark photoperiod. The light period was provided by LED illumination at a photosynthetic photon flux density of 100 μmol m⁻² s⁻¹, with temperatures maintained at 24 °C during the light period and 20 °C during the dark period. Plants were cultivated in a substrate composed of 50% Kekkila substrate, 25% grade 3 vermiculite and 25% perlite (3–6 mm). Pest control was performed using Stratiolaelaps scimitus and Steinernema feltiae (Koppert Corporation). The mutant genotypes were confirmed by PCR-based T-DNA genotyping using the LB-1.3 left-border primer in combination with gene-specific primers (O’Malley et al., 2015). Oligonucleotides used for genotyping are described in Table S1.

### Infection experiments

The TuMV isolate YC5 (NCBI accession AF530055.2) and cucumber mosaic virus (*Cucumovirus CMV*) strain FNY (NCBI accession NC002035) were used in the infection experiments. Both viruses were propagated in *Nicotiana benthamiana* plants before inoculation in arabidopsis. Viral inoculum was prepared by homogenizing 0.1 g of frozen infected *N. benthamiana* tissue in 1 mL of 50 mM sodium phosphate buffer (pH 7.0) supplemented with 3% polyethylene glycol and 10% carborundum. For mechanical inoculation, 5 μL of the resulting inoculum was applied to three leaves per plant. Mock-inoculated plants were treated following the same procedure using the corresponding buffer without infected plant material. Plants were inoculated 19 days after germination and left for three weeks for symptom scoring or collected at different days post-inoculation (DPI). For symptom progression evaluation, batches of 40 inoculated plants from each genotype were scored daily using the following scale: (0) no symptoms; (1) at least one leaf or stem with mild symptoms; (2) at least two leaves affected; (3) all rosette leaves affected; (4) all leaves affected with at least one displaying clear yellowing; (5) most leaves with yellowing phenotype; and (6) appearance of leaves with purpling or reddening phenotypes. To quantify the cumulative disease impact, the Area Under the Disease Progress Curve (AUDPC) was calculated for each individual plant. Statistical significance was assessed using a Benjamini-Hochberg (BH)-corrected pairwise Wilcoxon rank-sum test (Mann-Whitney U test). Biological replicates were composed of tissue pooled from nine plants for the omics data experiments, by pools of six plants for virus quantification by reverse transcription quantitative real-time polymerase chain reaction (RT-qPCR) and by individual plants for RT-qPCR gene expression confirmations.

### Viral and gene quantification

With the exception of small RNA-seq, total RNA was isolated from plant tissue using the GeneJET Plant RNA Purification Mini Kit (Thermo Scientific, K0801/K0802), following the manufacturer’s instructions. For gene expression and CMV accumulation RT-qPCR analyses, reverse transcription and amplification of DNAse-treated total RNA were performed using the PCRBIO 1-Step Go RT-PCR Kit (PCR Biosystems Ltd). Reactions were run on a StepOnePlus Real-Time PCR System (Applied Biosystems). The thermal profile consisted of reverse transcription at 45 °C for 10 min, followed by an initial denaturation step at 95 °C for 2 min and 40 amplification cycles of 95 °C for 5 s and 60 °C for 30 s. A melting-curve analysis was subsequently performed from 60 to 95 °C, with increments of 0.3 °C. The Miner software was used to calculate Ct values from raw fluorescence data (Zhao and Fernald, 2005). Transcript levels were normalized against the endogenous reference genes SAND and PP2A, and relative changes were calculated using the comparative ΔΔCt method (Czechowski et al., 2005). TuMV accumulation was determined using an absolute quantification approach. A standard curve was generated from serial dilutions of the corresponding TuMV isolate, allowing viral RNA levels in the experimental samples to be estimated based on the relationship between Ct values and the known concentration of the viral standard.

### Transcriptome preparation and analysis

Stranded, rRNA-depleted libraries prepared in Novogene Europe were sequenced on the NovaSeq X Plus Series (PE150) Illumina platform. Raw sequencing reads were initially assessed using FastQC v0.12.1 (https://github.com/s-andrews/FastQC). Adapter trimming and quality filtering were performed using Trim Galore v0.6.10 in paired-end mode (https://github.com/FelixKrueger/TrimGalore). The first 10 nucleotides (nt) of both read pairs were removed before reads were aligned against a custom reference genome consisting of the arabidopsis TAIR10 genome (Ensembl Plants release 62) together with the TuMV genome. Genome indexing (splice-junction overhang of 139 bp) and alignments were performed with STAR v2.7.11b using the AtRTD3 transcript annotation (Zhang et al., 2022). Alignments were generated as coordinate-sorted BAM files and indexed using SAMtools v1.22.1 (Li et al., 2009). Gene-level read counts were obtained with featureCounts v2.1.1 (Liao et al., 2014) using exon-level annotations from AtRTD3. Differential expression analyses were carried out in DESeq2 v1.52.0 (Love et al., 2014) in R version 4.6.1. Dispersion estimates were calculated using the DESeq2 negative-binomial framework, and log_2_ fold-change values were shrunk using the apeglm method (Zhu et al., 2019). Genes with a BH-adjusted *P*-value ≤ 0.05 were considered differentially expressed. Gene Ontology (GO) enrichment analyses were performed using the clusterProfiler package v2.1.8.2 (Yu et al., 2012). Biological Process (BP) terms were tested using arabidopsis gene annotations obtained through BioMart v2.68.0 (Durinck et al., 2005).

### ChIP-seq preparation and analysis

ChIP was performed from approximately 2 g of arabidopsis aerial tissue. Samples were crosslinked in nuclei isolation buffer (1 M sucrose, 5 mM KCl, 5 mM MgCl₂, 60 mM HEPES pH 8.0, 5 mM EDTA, 0.6% Triton X-100, protease inhibitors) supplemented with formaldehyde. Crosslinking was quenched with glycine, and the tissue homogenate was sequentially filtered through 100 µm and 30 µm meshes. Nuclei were collected by centrifugation and washed twice with EB2 buffer (10 mM Tris-HCl pH 8.0, 10 mM MgCl₂, 0.2 M sucrose, 1% Triton X-100, 1 mM EDTA, 5 mM β-mercaptoethanol, and protease inhibitors). Nuclei were lysed in nuclei lysis buffer (50 mM Tris-HCl pH 8.0, 10 mM EDTA, 1% SDS, and protease inhibitors) and chromatin was fragmented using a Diagenode Bioruptor sonicator. Samples were first sonicated for 10-12 cycles of 30 s ON and 30 s OFF at 4°C. Chromatin was subsequently diluted with ChIP dilution buffer (20 mM Tris-HCl pH 8.0, 167 mM NaCl, 1.1 mM EDTA and 1.1% Triton X-100) and subjected to a second round of sonication consisting of 11-13 cycles of 30 s ON and 60 s OFF at 4°C. For immunoprecipitation, chromatin was diluted in ChIP dilution buffer and incubated overnight at 4°C with rotation in the presence of ChIP-grade antibodies against total histone H3 (reference 07-690, Merck), H3K4m1 (reference AB8895, Abcam) and H3K36m3 (reference AB9050, Abcam). Immune complexes were captured using Protein A magnetic beads and incubated for 1.5 h at 4°C with rotation. Beads were sequentially washed twice with low-salt wash buffer (150 mM NaCl, 0.1% SDS, 1% Triton X-100, 2 mM EDTA and 20 mM Tris-HCl pH 8.0), twice with high-salt wash buffer (500 mM NaCl, 0.1% SDS, 1% Triton X-100, 2 mM EDTA and 20 mM Tris-HCl pH 8.0), and once with TE buffer. ChIP-derived DNA was purified using the GeneJET PCR Purification Kit (Thermo Fisher Scientific) according to the manufacturer’s instructions. Sequencing libraries were prepared from immunoprecipitated DNA using the NEBNext Ultra II DNA Library Prep Kit for Illumina (New England Biolabs), and individual libraries were indexed using the NEBNext Multiplex Oligos for Illumina kit (New England Biolabs). Two independent biological replicates were generated for each genotype, treatment, and histone mark. Libraries were sequenced on an Illumina NovaSeq 6000 platform to generate 150-bp paired-end reads at Novogene Europe.

Raw read quality evaluation and trimming were performed using the same tools as for the transcriptome. Trimming was done by retaining reads with a minimum Phred quality score of 20 and a minimum read length of 20 bp. Filtered reads were aligned against the arabidopsis genome (Ensembl Plants release 62) using Bowtie2 v1.3.1 (Langmead et al., 2009) with the “--very-sensitive” option. Only properly paired reads were retained (--no-mixed --no-discordant). PCR duplicates were removed using SAMtools markdup, and only uniquely aligned reads with mapping quality ≥30 were retained for subsequent analyses. Histone modification signals were quantified at the gene level using the AtRTD3 gene annotation. Read counts overlapping annotated genes were obtained using the summarizeOverlaps function from the GenomicAlignments package v.148.0 in union mode (Lawrence et al., 2013). Counts obtained from H3K4m1 or H3K36m3 immunoprecipitations were normalized against their corresponding total H3 control libraries by calculating log_2_[(ChIP+1)/(H3+1)] enrichment values for each gene. Changes in histone enrichment were calculated as differences between average normalized enrichment values across biological replicates. Distributions of mark change values were inspected individually for each contrast and cutoffs were applied for GO analysis and comparison with RNAseq data. Genome-wide enrichment profiles were generated by dividing the arabidopsis genome into non-overlapping 50-kb windows. Average read counts were calculated for each window and normalized as log_2_(ChIP/H3) enrichment values. GO enrichment analyses were performed as described for the transcriptome analysis. Genome browser visualizations were generated using Gviz v1.56.0 (Hahne and Ivanek, 2016). ChIP-seq and RNA-seq coverage tracks were visualized as counts per million (CPM)-normalized bigWig files generated with bamCoverage v3.5.4 from deepTools2 (Ramírez et al., 2016).

### Metabolome preparation and analysis

Metabolome analysis was performed on 21 mg of arabidopsis aerial tissue using the same three biological replicates as for transcriptome and ChIP-seq. Arabidopsis leaf samples were analyzed using ultra-high-performance liquid chromatography coupled to quadrupole time-of-flight mass spectrometry (UHPLC-QTOF-MS) at the Swedish Metabolomics Centre (SMC, Umeå, Sweden). Samples were analyzed in both positive and negative ionization modes. In addition, pooled quality-control (QC) samples, QC dilution-series samples, and extraction blanks were included throughout the analytical sequence to monitor analytical performance and contamination. Tandem mass spectrometry (MS/MS) data were acquired from QC samples to support metabolite annotation. Metabolites were identified using a targeted processing workflow based on accurate mass and retention time matching against the SMC metabolite libraries. Both general metabolite and plant-specific metabolite databases were used for annotation.

For each metabolite, differences between experimental groups were assessed using BH-corrected two-sided Student’s t-tests. Metabolite fold-change heatmaps were generated using mean log_2_-transformed metabolite abundances for each comparison. Log_2_ fold-changes (log_2_FC) were calculated between the average metabolite abundances of the two groups being compared. Only metabolites showing significant differences (*P*_adj_ < 0.05) in at least one of the relevant contrasts were retained for heatmap visualization using the pheatmap v1.0.13 package.

### Small RNA preparation and analysis

Small RNA (sRNA)-enriched fractions were isolated using a phenol/LiCl-based extraction procedure (Oliveira et al., 2015). Libraries were prepared in Novogene Europe by sequential ligation of 3’ and 5’ adapters, followed by reverse transcription, PCR amplification and size selection of 18-40 nt inserts prior to Illumina single-end 50-bp sequencing.

The quality of raw sequencing reads was evaluated and trimmed as previously described for the transcriptome. The 3′ adapter sequences were removed during the Trim Galore step. Only reads between 18 and 30 nucleotides in length were retained for downstream analyses. Reads corresponding to structural RNAs were removed through subtractive mapping against a custom database of arabidopsis rRNA and tRNA sequences using Bowtie (Langmead et al., 2009), allowing no mismatches. Filtered reads were mapped to the same arabidopsis+TuMV combined genome described in the transcriptome analysis using srnaMapper (Zytnicki and Gaspin, 2022). Mapping was performed allowing a maximum of one mismatch per read. Reads mapping to up to 50 genomic locations were retained for further analysis. Sequence abundance was normalized as CPM mapped reads. Read-length distributions were calculated separately for virus-derived and plant-derived sRNAs. For each biological replicate, CPM values were summed for each size class and subsequently averaged across replicates within each genotype. Mean abundance and standard deviation were used for graphical visualization of sRNA size profiles.

### AIP treatment

To treat each plant, 10 mL of a 100 μM water-diluted 2-aminoindan-2-phosphonic acid (AIP) solution (10% of pot volume) was administered directly to the substrate, avoiding contact with aerial parts. The first AIP treatment was applied 2 days before virus inoculation. Plants were inoculated with TuMV at 19 days of age, and a second AIP treatment was applied 3 h after inoculation. Subsequent treatments were performed at 2, 4, 7, 9, 11, 14, 16, and 18 DPI. A water solution was applied in control plants at the same time points.

## Results

To investigate the roles of the ATX1 and SDG8 proteins during antiviral responses, a multi-omics approach was used, integrating chromatin, transcriptome, sRNA-seq, and metabolome analysis in infected and control plants. Furthermore, because susceptibility to infection can be influenced by pre-existing growth-defense states, uninfected *atx1* and *sdg8* mutant plants were first compared to wild-type (WT) plants.

### ATX1 and SDG8 possess distinct basal defense-associated programs

Genome-wide analysis of H3K4m1 and H3K36m3 marks revealed that deficiencies in both epigenetic proteins resulted in increased levels of their respective marks at the chromosomal level (Fig. S1A). To quantify chromatin alterations at the gene level, normalized enrichment methylation values were calculated for all annotated genes. The resulting gene mark distributions presented a mean normalized log_2_ mark changes of around 0.39 and 0.38 for H3K4m1 and H3K36m3, respectively (Fig. S1B). This result suggests that, consistent with the observed chromosomal-level changes, genes in mutants have more modest gains than losses of marks. Most genes that gained marks in *sdg8* also gained marks in *atx1* (∼90% overlap), whereas those losing marks showed much lower overlap between mutants (∼17%) (Fig. S1C). Although the global distributions were shifted toward positive values, most individual mark changes were relatively small (Fig. S1B). To focus on genes showing stronger chromatin remodeling, subsequent functional analyses were restricted to loci exhibiting normalized log_2_ mark changes greater than 0.2 or lower than -0.2. This threshold enriched for genes displaying the most pronounced gains or losses of histone marks and reduced the influence of minor genome-wide shifts. GO analysis of genes showing altered histone enrichment suggested that both mutants affected stress-related pathways, although with contrasting directions. In *atx1*, genes losing H3K4m1 were enriched in stress, nitrogen, and energy metabolism functions. In *sdg8*, genes gaining H3K36m3 were associated with structural defense and specialized metabolism, whereas genes losing marks were enriched in immune signaling, environmental responses, photosynthesis, and developmental programs (Table S2).

Transcriptomes were collected from the same plants to assess the effects of these chromatin alterations at the RNA level. Transcriptional effects were substantially stronger in *sdg8* than in *atx1*, with more than threefold higher numbers of differentially expressed genes (DEGs) (Fig. S2A and Table S3). In line with the observed ChIP losses, the *atx1* transcriptome presented altered GO terms linked to primary metabolism, amino acid, and energy-related metabolisms (Fig. S2B). Although not seen in ChIP data, *atx1* transcriptome-repressed genes contained GO terms related to developmental, structural, and environmental sensing functions. Despite the observed reduction of H3K4m1 in several stress-related loci, *atx1* plants displayed transcriptional increases of numerous defense- and stress-associated pathways (Fig. S2B). In *sdg8* plants, chromatin and transcription data were often well aligned in GO terms. Several GO categories identified in *sdg8* ChIP-seq data were semantically represented in the transcriptome. This included the activation of GO terms associated with structural defense and specialized metabolism, as well as the inhibition of many immune-related responses, abscisic acid (ABA), stress signaling, environmental responsiveness, photosynthesis, and development (Fig. S2B).

Genes with coordinated changes in chromatin state and transcript abundance were found using integrative analysis of ChIP-seq and RNA-seq data (Table S4). These groups are more likely to be enriched in direct targets of ATX1 and SDG8. The subset of genes with H3K4m1 increases, and higher expression provided a more consistent set of functions in *atx1*, including GO terms related to stress responses, immune signaling, senescence, and environmental signaling (Fig. 1A and Table S5). Genes that lose H3K4m1 and become transcriptionally repressed in *atx1* had small enrichment in developmental and light-response processes (Fig. 1A and Table S5). For *sdg8*, the intersection of chromatin and transcriptome data revealed patterns consistent with those previously identified: coordinated mark gain and induction of genes involved in structural reinforcement, specialized metabolism, and development, and mark loss and repression of genes related to immunity (including “response to virus”), light signaling, and photosynthesis (Fig. 1A and Table S5).

**Figure 1:**
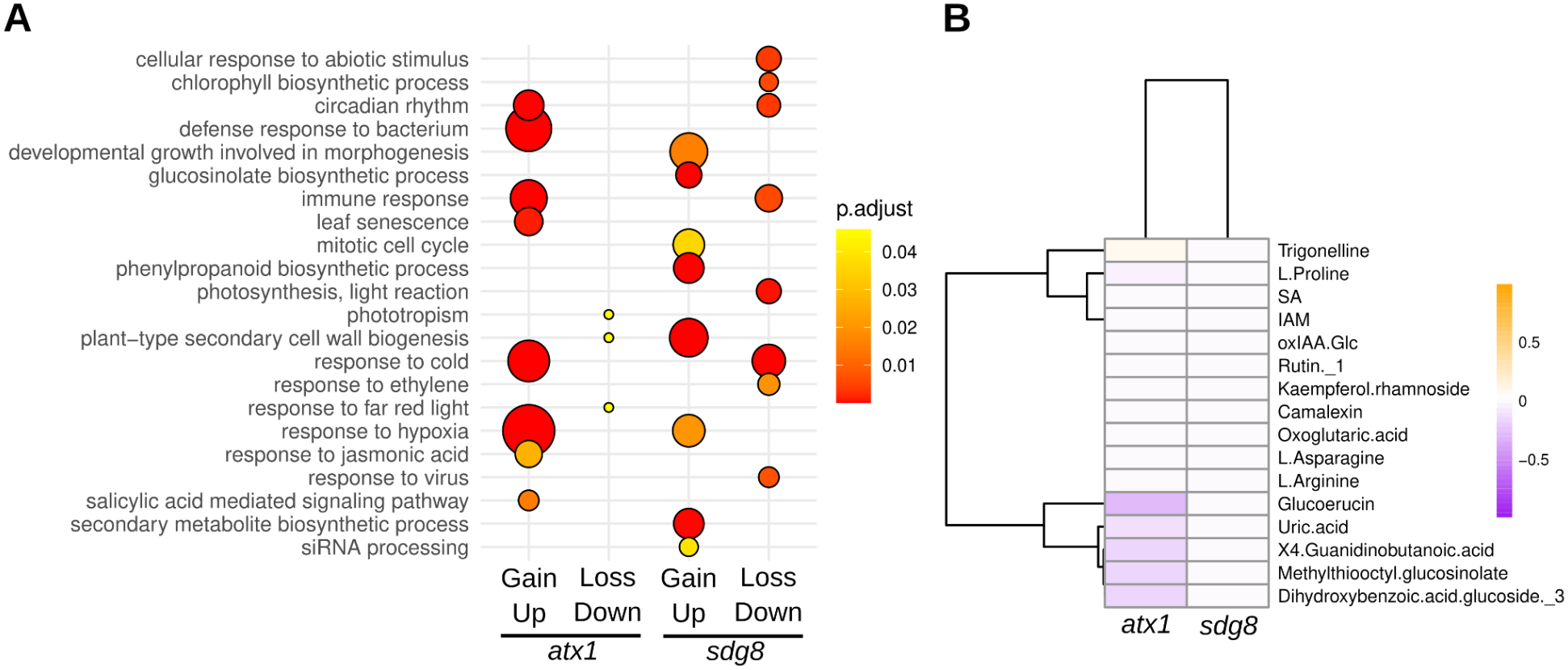
Basal chromatin, transcriptional, and metabolic programs in *atx1* and *sdg8* plants prior to infection. Contrasts were made between uninfected mutants and uninfected wild-type plants. **(A)** Integrated ChIP-seq and RNA-seq analyses showing selected Gene Ontology (GO) enrichments among genes displaying coordinated chromatin and transcriptional changes in mock-grown plants. Candidate direct targets were defined as genes exhibiting chromatin gain together with transcriptional induction or chromatin loss together with transcriptional repression. Circle sizes indicate enrichment magnitude, whereas colors represent adjusted *P* values (p.adjust). The full list of GO terms can be found in Table S5. **(B)** Metabolite abundance heatmap showing selected metabolites significantly altered between mutant and WT plants under mock conditions. Color codes represent log_2_ fold changes between the average metabolite abundances of the two groups being compared. The full list of metabolites can be found in Table S6.

Taken together, the chromatin and transcriptome results indicated an elevated stress/defense response and loss of normal developmental programs in *atx1*, as well as immune repression possibly associated with structural/developmental reinforcement and induction of specialized metabolic genes in *sdg8*. To determine if the modifications in chromatin and transcriptome landscapes identified in the mutant lines have direct effects on plant physiology, metabolomic data were obtained. In contrast to the transcriptional alterations observed in both mutants, metabolomic changes were surprisingly limited. Only 7 of the 164 compounds identified in a targeted analysis showed statistically significant minor accumulation differences between WT and *atx1* plants, and none for sdg8 plants (Fig. 1B and Table S6). Nevertheless, the metabolites altered in *atx1* consistently pointed toward a stress-associated metabolic imbalance. Trigonelline, a stress-protecting metabolite, was the only significantly increased compound in *atx1* (Fig. 1B). This rise was accompanied by a decrease in proline accumulation, one of the most significant stress-protective metabolites in plants (Verbruggen and Hermans, 2008). Interestingly, two defense-related glucosinolates (glucoerucin and methylthiooctyl glucosinolate) had lower levels in *atx1* compared to WT.

Overall, at basal levels, *atx1* seems to have increased expression of defense and stress responses, in conjunction with the repression of developmental programs. Most of these changes were likely minor and compensated for by other pathways, thus having little effect on the metabolome. However, the detected compound alterations indicate that *atx1* plants could be in a pre-stress state, possibly with weakened defenses in comparison with WT plants. In contrast, the *sdg8* metabolome did not change at basal levels, suggesting that this genotype may not have active defensive circuits but could rather be in a preparatory metabolic state at chromatin and transcript levels while having repressed immunity responses. Both mutants showed signs of disconnection between transcriptome and metabolome, but the effect was more pronounced in *sdg8*, which exhibited bigger transcriptional reorganization without any visible metabolic changes.

### Lack of ATX1 and SDG8 results in varying viral susceptibility

To determine how ATX1 and SDG8 influence antiviral outcomes, WT, *atx1*, and *sdg8* plants were challenged with the potyvirus TuMV. Symptoms were assessed daily for three weeks on a scale of 0 to 6, with the highest number representing the worst symptoms. Disease progression in WT plants followed expected visual patterns, with early flower stem curling, and leaf deformation, followed by late severe leaf yellowing and purpling. The *atx1* mutant line showed a similar pattern of disease progression in the early stages, with greater symptomatology at later time points (Fig. 2A). In contrast, *sdg8* plants exhibited consistently milder symptoms throughout infection. Although late-stage yellowing and purpling still occurred, symptom severity remained markedly lower than in WT and *atx1* plants (Fig. 2A and 2B). The area under the disease progression curve (AUDPC) values were calculated to determine if the mutants showed any overall differences in disease susceptibility. Consistent with symptom progression trends, AUDPC values did not differ significantly between WT and *atx1* plants, whereas *sdg8* plants exhibited approximately 50% lower AUDPC values (Fig. 2C). To find out if the observed symptom variations were reflected in virus accumulation levels, viral transcripts were quantified by RT-qPCR at three time points: early, mid, and late infection stages (7, 10, and 14 DPI, respectively). TuMV accumulation was higher in *atx1* than in WT at all time points analyzed, with the differences becoming more pronounced later, consistent with the symptoms (Fig. 2D). Strikingly, the reduction in symptom severity observed in *sdg8* was not accompanied by reduced viral accumulation (Fig. 2D). This divergence between symptom severity and viral load is consistent with a tolerance-like response rather than enhanced resistance.

**Figure 2:**
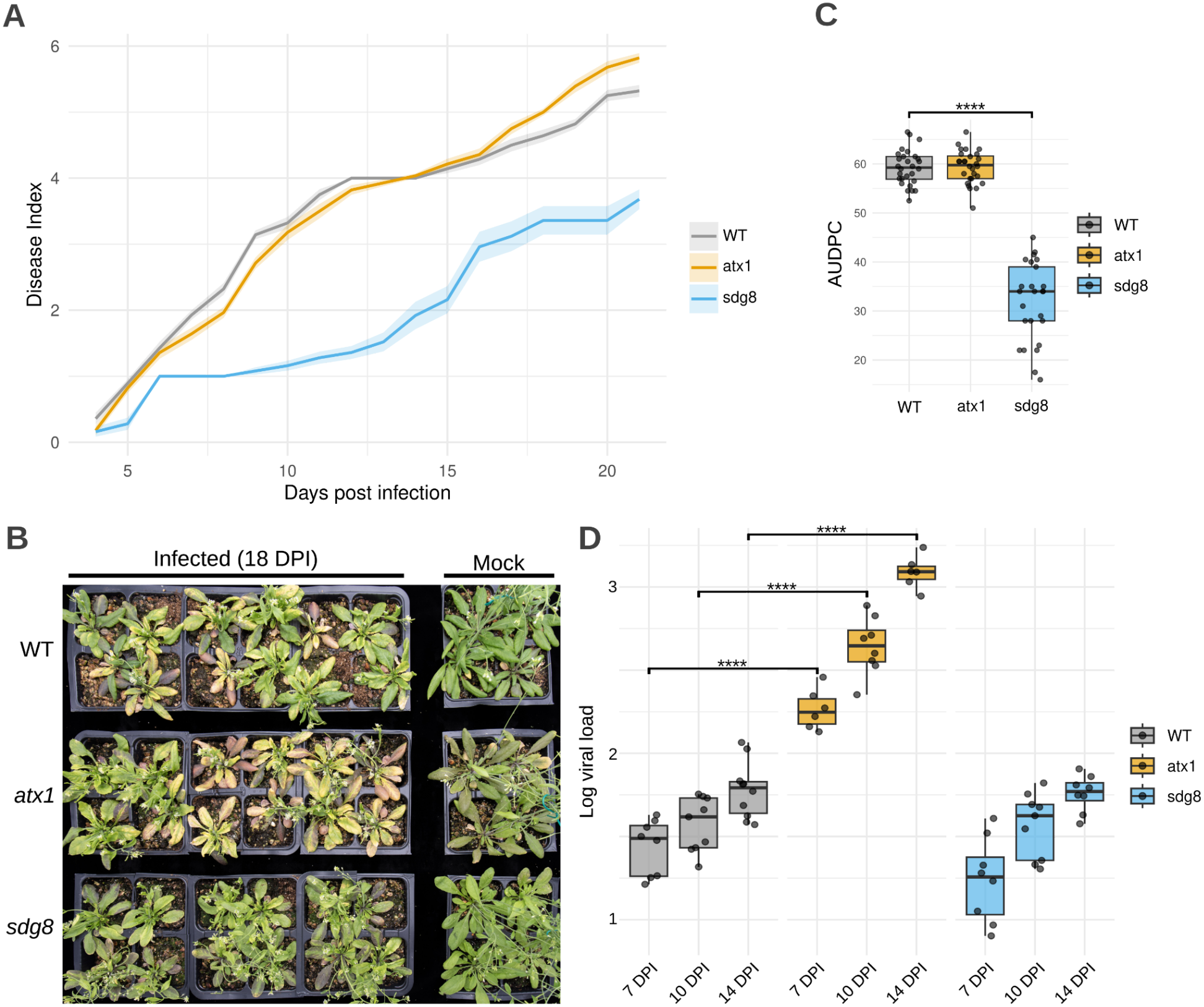
Loss of ATX1 and SDG8 leads to contrasting antiviral outcomes. **(A)** Disease progression of WT, atx1, and sdg8 plants following TuMV infection. Symptoms were rated from 0 to 6, with the highest number indicating the worst symptoms. **(B)** Representative symptoms observed at 18 days post inoculation (DPI). **(C)** Area under the disease progression curve (AUDPC) calculated from symptom scores. Benjamini-Hochberg (BH)-adjusted pairwise Wilcoxon rank-sum (Mann-Whitney U) tests were performed; **** *P_adj_ <* 0.0001. **(D)** Viral accumulation measured by absolute RT-qPCR at 7, 10, and 14 days post-inoculation (DPI). Pairwise t-test comparisons were performed with BH correction tests; **** *P_adj_ <* 0.0001.

To determine if the observed viral tolerance feature in *sdg8* was specific to TuMV, plants were also challenged with the evolutionarily unrelated *Cucumovirus* CMV. CMV induced milder symptoms overall than TuMV (Fig. S3A). However, disease progression trends were largely consistent with that seen for the potyvirus, with similar levels in WT and *axt1* plants and reduced symptomatology in *sdg8* plants (Fig. S3B). Similar to the TuMV pathosystem, CMV accumulation in *sdg8* plants remained statistically indistinguishable from WT despite the significantly reduced symptom severity (Fig. S3C). These findings suggested that the observed RNA viral tolerance phenotype in *sdg8* was a genotype characteristic rather than a virus-specific trait.

Taken together, these findings revealed that the two epigenetic mutants displayed substantially distinct antiviral outcomes. Despite constitutive activation of defense-associated transcriptional programs, *atx1* plants presented no improvement in disease progression and instead showed increased symptomatology and viral accumulation at later stages. In contrast, *sdg8* plants exhibited a robust tolerance-like response characterized by reduced symptom severity despite maintaining WT-like viral loads in both TuMV and CMV infections.

### ATX1 and SDG8 coordinate distinct antiviral response strategies

To investigate the molecular basis of mutants’ contrasting antiviral strategies, TuMV-induced chromatin, transcriptional, and metabolic reprogramming were obtained for WT, *atx1* and *sdg8* plants. Significant alterations in both H3K4m1 and H3K36m3 marks were detected when infected plants were compared to mock plants of the same age at 14 DPI. Comparison of infected and mock-treated WT plants revealed genome-wide increases in both H3K4m1 and H3K36m3 enrichment (Fig. 3A). These shifts were also observed at the genic level, with mean increases in log_2_-transformed normalized counts of 0.29 and 0.94 for the H3K4m1 and H3K36m3 marks, respectively (Fig. 3B). However, the corresponding marks failed to accumulate in mutant plants during infection, indicating major alterations in chromatin responses to TuMV (Fig. 3A and 3B). The extent of change in the mutants was greater for the H3K36m3 marks, with declines in log_2_-transformed normalized counts of 0.33 of H3K4m1 in *atx1* and 1.11 of H3K36m3 in *sdg8* (Fig. 3A and 3B). Most responsive H3K4m1 gains were genotype-specific, whereas H3K36m3 losses showed extensive sharing between WT and *sdg8* plants (Fig. S4). To identify the biological processes most strongly associated with infection-induced chromatin remodeling, subsequent functional analyses were restricted to genes within the upper and lower quartiles of the mark-change distributions. GO analyses indicated that infection-induced H3K4m1 and H3K36m3 remodeling affected distinct biological processes. In WT plants, H3K4m1 gains were associated primarily with regulatory and chromosomal functions, whereas H3K36m3 gains were enriched in defense-associated metabolic and cell-wall-related processes (Table S2). Consistent with these differences, *atx1* preferentially lost H3K4m1 from stress-signaling genes, whereas *sdg8* predominantly lost H3K36m3 from specialized-metabolism pathways (Table S2), suggesting that the two marks support complementary infection programs.

**Figure 3:**
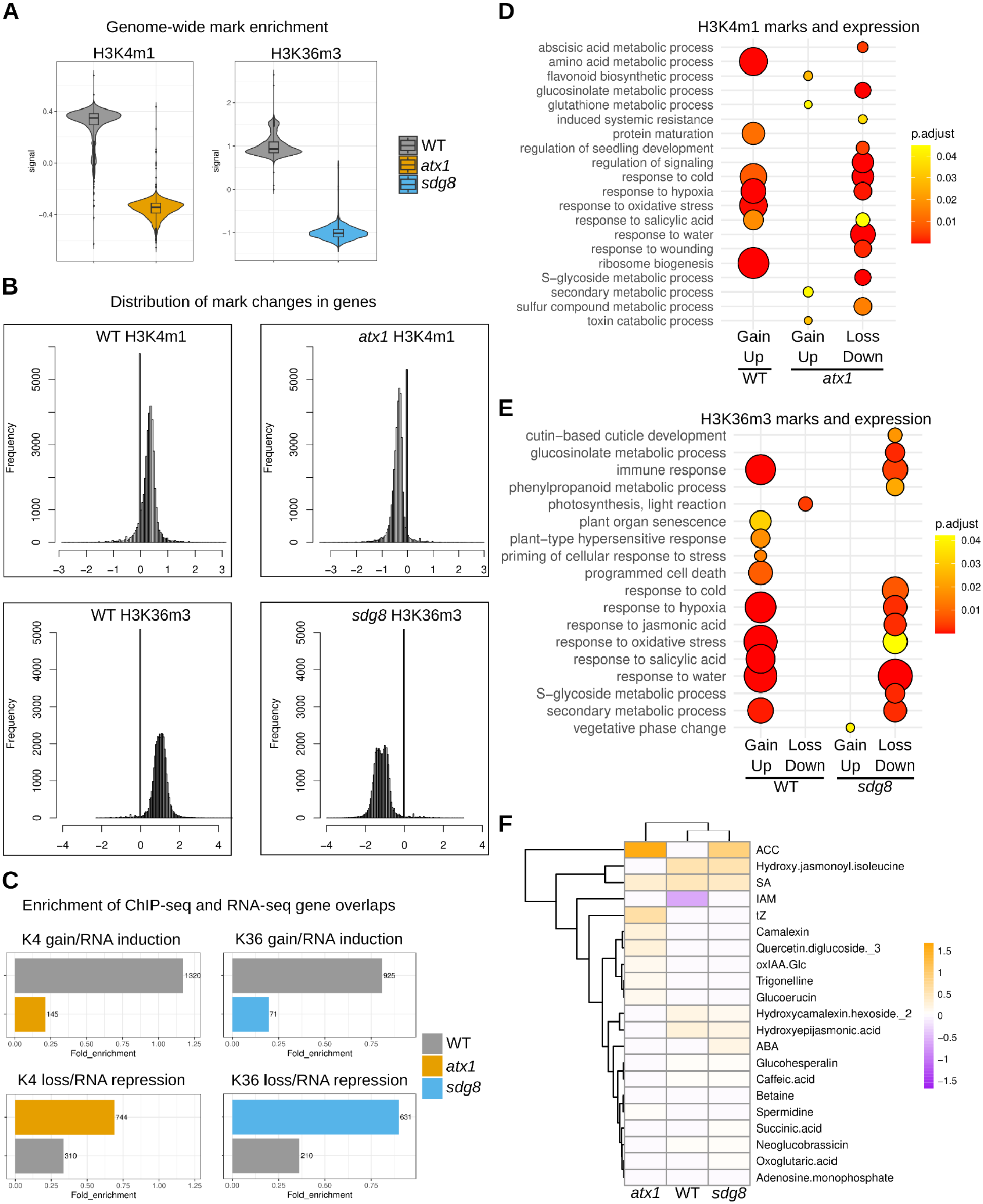
Responses of wild-type (WT), *atx1*, and *sdg8* plants to TuMV infection. For each genotype, contrasts were made between uninfected and infected plants. **(A)** Genome-wide changes in H3K4m1 and H3K36m3 enrichment following infection. Enrichment profiles were calculated across non-overlapping 50-kb genomic windows. Positive values indicate increased enrichment in infected plants relative to mock-treated plants, whereas negative values indicate reduced enrichment. **(B)** Distribution of infection-induced chromatin changes across annotated genes. Positive values indicate increased genic chromatin enrichment in infected plants relative to mock-treated plants, whereas negative values indicate reduced enrichment. **(C)** Enrichment of overlaps between ChIP-seq and RNA-seq datasets. Fold enrichment represents the ratio between observed and expected overlaps. Numbers displayed above the bars represent the quantity of genes that overlap between the ChIP and RNA-seq datasets. **(D)** Gene Ontology (GO) enrichment analysis of genes displaying coordinated H3K4m1 changes and transcriptional responses during infection. **(E)** GO enrichment analysis of genes displaying coordinated H3K36m3 changes and transcriptional responses during infection. For (D) and (E), candidate direct targets were defined as genes displaying coordinated chromatin and transcriptional responses. Circle sizes indicate enrichment magnitude, whereas colors represent adjusted *P* values (p.adjust). The full list of GO terms can be found in Table S5. **(F)** Metabolite abundance heatmap showing selected metabolites significantly altered between mock-treated and infected plants. Colors represent log_2_ fold changes between the average metabolite abundances of the two groups being compared. The full list of metabolites can be found in Table S6.

Transcriptomes from infected and control plants were analyzed to determine the impact of the observed chromatin alterations. Virus quantification using RNA-seq reads corroborated the trends in viral loads seen by RT-qPCR (Fig. 2D and Fig. S5A). WT and *atx1* plants mounted substantially broader transcriptional responses than *sdg8* plants, generating approximately 1.5-fold more DEGs (Fig. S5B). WT and *atx1* plants had comparable GO enrichment patterns, with stimulated terms dominated by immunity, amino acid, protein, and glucose metabolism, and repressed terms related to photosynthesis, abiotic stress, auxin, signaling, and development (Fig. S5C). Notably, *sdg8* differed from this trend by inducing development and cell cycle programs while inhibiting specific immune-related classes and ABA responses (Fig. S5C).

In all genotypes, genes showing coordinated chromatin and transcriptional responses occurred more frequently than expected by chance, particularly for gains of marks associated with gene induction and for losses of marks associated with repression (Fig. 3C). This analysis revealed that genes that gain H3K4m1 marks and were activated in WT plants were enriched in GO terms linked to SA responses, certain abiotic stress terms, and amino acid- and protein-related classes (Fig. 3D and Table S5). These terms partially correspond to those reported in the full transcriptome analysis (Fig. S5C). In contrast to the overall aligned tendencies shown in the transcriptome data for these two genotypes (Fig. 3D and Fig. S5C), *atx1* lacked all of the major H3K4m1 GO terms linked to infection in WT plants. These findings support the hypothesis that genes with coordinated changes in marks and expression were more likely to be enriched in direct ATX1 targets than all deregulated genes identified by the transcriptome analysis. Despite their small numbers, genes gaining marks and induction in *atx1* plants showed enrichments in specialized metabolism (flavonoids, detoxification, and glutathione). At the same time, this mutant lost chromatin support for canonical defense, stress-signaling, and developmental programs (Fig. 3D and Table S5). The majority of the immunity-related classes identified by whole transcriptome analysis in WT plants under infection were only detected in the integrated H3K36m3 ChIP-seq and RNA-seq analyses. Immune-related GO enrichment terms dominated the list of genes with H3K36m3 gains and induction. Only photosynthesis-related genes were enriched in the group of genes that lose and repress their marks during infection in WT plants. These results suggest that H3K4m1- and H3K36m3-associated chromatin remodeling support distinct aspects of the antiviral response, with H3K4m1 being more closely associated with stress-signaling functions and H3K36m3 with activation of canonical immune programs. For *sdg8* plants, the integrated analysis closely mirrored what was observed with general chromatin and transcriptome changes: minor development induction and substantial repression of immunity, abiotic stress response, and specialized metabolism (Fig. 3E and Table S5).

We next asked whether these chromatin and transcriptional programs were reflected at the metabolic level. WT plants accumulated compounds associated with canonical defense activation, including SA, jasmonate-related metabolites, and *Brassicaceae* phytoalexins, consistent with the strong immune activation detected by chromatin and transcriptomic analyses. (Fig. 3F and Table S6). A significant decrease in WT metabolites was mostly associated with the auxin precursor indole-3-acetamide (IAM). The observed transcriptional patterns of *atx1* were only partially reproduced at the metabolite level (Fig. 3F and Table S6). Consistent with chromatin and transcriptional patterns, infected *atx1* plants accumulated flavonoids and other stress-buffering metabolites. Together, these findings suggest that the loss of ATX1 redirects infection responses away from immune signaling and toward detoxification-associated metabolic programs. The *sdg8* response differed markedly from that of *atx1*. Surprisingly, the metabolomic analyses in *sdg8* plants revealed accumulation or maintenance of glucosinolates, phenylpropanoids, flavonoids, and camalexin-related compounds despite the coordinated chromatin and transcriptional repression of their corresponding pathways (Fig. 3F and Table S6). Thus, unlike WT plants, whose transcriptional and metabolic responses were generally aligned, *sdg8* plants exhibited divergence between the transcriptome and metabolome. This pattern suggests that defense-associated metabolites can be maintained through mechanisms operating independently of canonical SDG8-dependent transcriptional activation, providing a potential mechanistic explanation for the reduced symptom severity observed in *sdg8* plants.

Collectively, the responsive-stage analyses revealed three distinct strategies. WT plants activated coordinated chromatin, transcriptional, and metabolic defense programs. In line with enhanced symptoms, lack of ATX1 prevented the full activation of canonical immune pathways and shifted responses to detoxification-associated metabolism. In contrast, *sdg8* plants displayed widespread repression of infection-responsive transcriptional programs while maintaining many defense-associated metabolites, resulting in transcriptome-metabolome decoupling.

### Distinct chromatin-associated antiviral programs emerge in infected *atx1* and *sdg8* plants

To determine the chromatin-associated programs that drive the different antiviral responses of *sdg8* and *atx1*, infected WT plants and infected mutants were directly compared. Integrated ChIP-seq and RNA-seq analyses revealed a clear and severe trend of mark loss associated with gene suppression in both infected mutants compared to WT-infected plants (Fig. 4A and Table S4). These findings supported prior analyzes that showed gains in marks and induction of expression in GO terms linked to toxin and glutathione metabolism in *atx1*, as well as mark loss and gene repression of defense-related genes in both mutants (Fig. 4A and Table S4).

**Figure 4:**
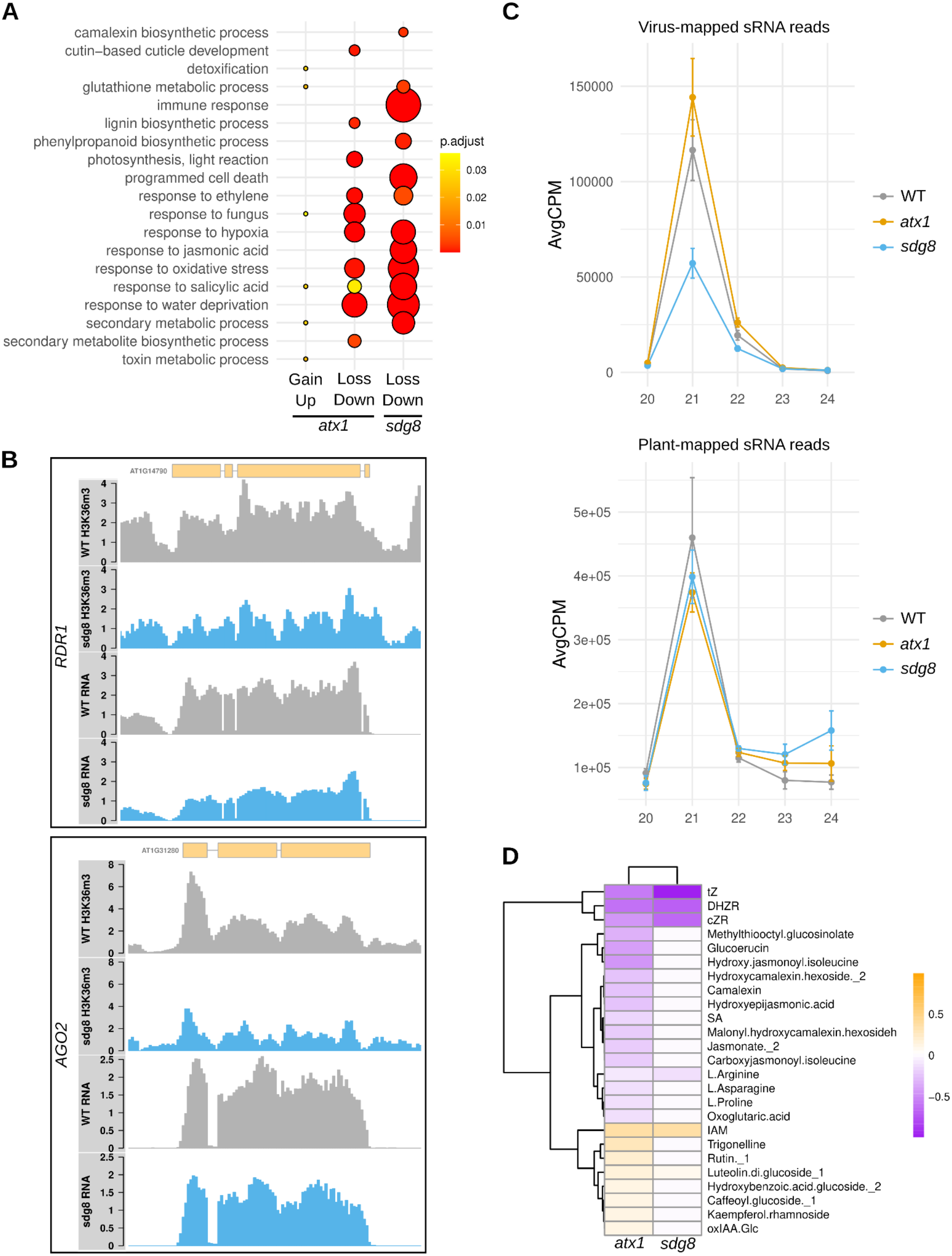
Integrated analyses reveal altered antiviral RNA silencing and transcriptome–metabolome divergence in sdg8 plants. **(A)** Gene Ontology (GO) enrichment analysis of genes exhibiting coordinated chromatin and transcriptional changes in infected mutants relative to infected WT plants. Circle sizes indicate enrichment magnitude, whereas colors represent adjusted *P* values (p.adjust). The full list of GO terms can be found in Table S5. **(B)** Genome browser views showing H3K36m3 enrichment and transcript abundance at the antiviral RNA-silencing genes *AGO2* and *RDR1* in WT- and *sdg8*-infected plants. Values represent normalized counts per million (CPM) from bamCoverage-generated bigWig files. **(C)** Size distributions of virus-derived and endogenous plant-derived small RNAs in infected WT, *atx1*, and *sdg8* plants. **(D)** Metabolite heat map comparing infected mutants with infected WT plants. Colors represent log_2_ fold changes between the average metabolite abundances of the two groups being compared. The full list of metabolites can be found in Table S6.

During infection, defense suppression was notably impaired in *sdg8*. Given that RNA silencing mechanisms are one of the most well-studied antiviral immune systems in plants, the expression of genes associated with this pathway and the related RdDM pathway was investigated. Infected *sdg8* plants had higher expression of certain RdDM-related genes than infected WT plants (Fig. S6A). Integrated ChIP-seq and RNA-seq analyses identified *AGO2* and *RDR1* as candidates for direct SDG8 targets. Both genes exhibited coordinated losses of H3K36m3 and transcriptional repression in infected *sdg8* plants (Fig. 4B and Table S4). Given their well-established roles in antiviral RNA silencing (Garcia-Ruiz et al., 2010; Garcia-Ruiz et al., 2015), these genes represent plausible links between chromatin remodeling and antiviral defense responses in *sdg8*.

Small RNA-seq data were evaluated to verify the potential consequences of the observed alterations in RNA silencing genes during infection. The profiles of viral-mapped reads followed the expected pattern of higher accumulation of 21-nt siRNAs, followed by 22-nt siRNAs in all three genotypes (Fig. 4C). As expected from viral load quantifications, *atx1* plants had slightly more virus-mapped 21- and 22-nt siRNAs than WT plants. Consistent with reduced expression of *AGO2* and *RDR1*, *sdg8* plants accumulated significantly fewer 21-nt virus-derived siRNAs than WT plants despite comparable viral loads (Fig. 4C). This reduction appears to be virus-specific, as the number of reads mapping to the plant genome did not differ significantly across genotypes (Fig. 4D). Interestingly, *sdg8* exhibited higher quantities of 24-nt siRNAs than WT and *atx1* (Fig. 4D). Increased accumulation of 24-nt siRNAs in *sdg8* was accompanied by elevated expression of several RdDM-related genes and altered transposon expression (Fig. S6A and S6B). These observations suggest that chromatin perturbation in *sdg8* may also affect pathways associated with DNA methylation and transposon regulation. Together, these findings indicate that SDG8-dependent chromatin alterations affect not only classical defense genes but also core components of antiviral RNA silencing. We next asked whether these chromatin and transcriptional changes affected the metabolic responses of infected plants.

The direct contrast between infected plants revealed substantial and clear metabolomic differences in both mutants. In total, *atx1*-infected plants showed increased accumulation of 8 metabolites while decreasing 17 others (Fig. 4D). Only five compounds showed differences in accumulation between *sdg8* and WT-infected plants (Fig. 4D). These results are consistent with previous analyses indicating that *atx1* plants have greater metabolic dysregulation, while *sdg8* plants have more stable ones, despite chromatin and transcriptional suppression of several defensive responses. Remarkably, many of the pathways that exhibited coordinated H3K36 loss and transcriptional repression in *sdg8*, including glucosinolate, phenylpropanoid, and defense-related pathways, retained normal or elevated metabolite levels (Fig. 4D). This represents the clearest example of transcriptome-metabolome divergence observed in the study. The stability of SA accumulation in *sdg8* plants during infection was especially notable. Almost all SA-related genes were found to be slightly repressed in *sdg8*-infected plants compared to WT-infected ones (Fig. S6C and Table S3). Some of these genes were even suppressed at basal levels in *sdg8*. This pattern of suppression was validated by RT-qPCR in genes associated with both the SA synthesis and downstream signaling throughout mock, early, and late infection phases in an independent experiment (Fig. S6D). Despite widespread repression of SA-associated genes, *PHENYL ALANINE AMMONIA-LYASE 3* (*PAL3*) and *PAL4*, which contribute to an alternative SA biosynthetic route, were induced in infected *sdg8* plants (Fig. S6C). *PAL4* upregulation was already evident under basal conditions and was independently confirmed by RT-qPCR (Fig. S6D).

Collectively, these results indicate that infection-induced chromatin remodeling in *sdg8* affects both immune transcriptional programs and antiviral RNA-silencing components. Although causal relationships cannot be established from these data alone, the results are consistent with a partial impairment of antiviral RNA-silencing responses in *sdg8*. Nevertheless, defense-associated metabolites remain largely preserved, revealing transcriptome-metabolome divergence. The selective induction of PAL-dependent pathways suggested that phenylpropanoid metabolism might contribute to symptom buffering despite widespread suppression of canonical immune gene expression in *sdg8* plants.

### PAL-dependent metabolism contributes to symptom buffering in *sdg8*

One of the most important emergent aspects of *sdg8* was the suppression of defenses at both the chromatin and RNA levels, lower disruption of structural expression programs, and the maintenance or growth of defensive metabolites. In contrast to the generalized repression of immune-related transcriptional programs in *sdg8* plants, PAL3 and PAL4 remained induced and multiple phenylpropanoid-associated metabolites were maintained or accumulated. These observations suggested that PAL-dependent metabolism could contribute to the symptom-buffering phenotype of *sdg8* plants. This pathway uses phenylalanine as a precursor to produce alternative SA, but it also plays a role in the synthesis of many specialized metabolites. To test this hypothesis, a pharmacological treatment using the PAL inhibitor 2-aminoindan-2-phosphonic acid (AIP) was undertaken on WT and *sdg8* plants.

In uninfected plants, AIP treatment reduced overall plant size as well as the quantity and length of flower stems (Fig. 5A). In WT-infected plants, AIP treatment increased symptom levels, indicating that the PAL-dependent metabolism contributes generally to limiting disease symptoms during TuMV infection (Fig. 5A and 5B). Treated plants showed less of the characteristic leaf purpling but more prominent leaf yellowing. These effects of AIP treatment are in line with earlier findings that genetic disruption of PAL activity results in decreased plant growth, increased vulnerability to non-viral diseases, and altered phenylpropanoid production (Huang et al., 2010). In *sdg8* plants, the effects of AIP treatment were stronger than in WT plants, to the point where the plant’s characteristic mild viral symptomatology was completely eliminated (Fig. 5A and 5B). However, AIP treatment had no significant effect on viral load levels in neither of the two genotypes (Fig. 5C). These findings suggest that PAL-dependent metabolism contributes to disease outcome but exerts little influence on viral replication, a pattern consistent with a tolerance-like phenotype in *sdg8* plants. Overall, these results provided a functional support for the multi-omics prediction that PAL-dependent metabolic processes may contribute to symptom buffering during TuMV infection.

**Figure 5:**
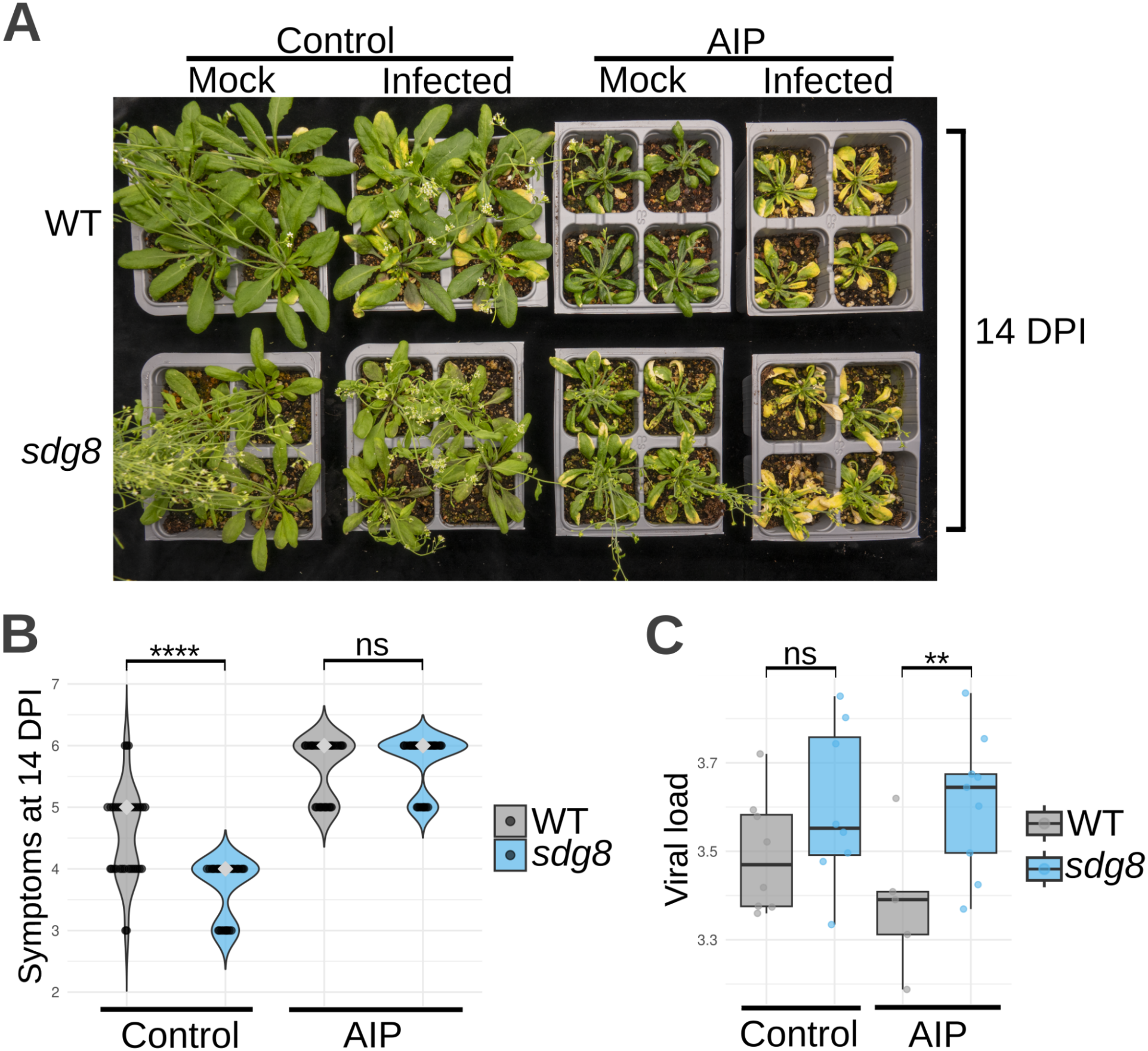
PAL-dependent metabolism contributes to symptom buffering during TuMV infection. **(A)** Representative WT and *sdg8* plants treated with water (control) or the phenylalanine ammonia-lyase inhibitor 2-aminoindan-2-phosphonic acid (AIP) under mock and infected conditions. **(B)** Symptom severity at 14 days post-inoculation (DPI). The numbers indicate a scale established in the methods, where higher values correspond to more severe symptoms. **(C)** Viral accumulation measured by absolute RT-qPCR in infected plants treated with water or AIP. AIP treatment abolished the characteristic low-symptom phenotype of sdg8 plants while having little effect on viral accumulation. Pairwise t-test comparisons were performed with Benjamini-Hochberg correction tests; **** *P_adj_*< 0.0001; ** *P_adj_* < 0.01; ns: non-significant.

## Discussion

Histone H3K36 trimethylation (H3K36m3) and H3K4 monomethylation (H3K4m1) have both been implicated in plant stress responses, but their roles during viral infection remain poorly understood. H3K36m3, largely deposited by SDG8, has been extensively studied in developmental processes and responses to bacterial and fungal pathogens, where it promotes transcription of defense-associated genes (Kang et al., 2022; Haider and Farrona, 2024). By contrast, the biological functions of H3K4m1 remain less explored than those of H3K4 di- and trimethylation, although evidence links this mark to abiotic stress responses, bacterial immunity, and defense priming (Jaskiewicz et al., 2011; Noh et al., 2021). Despite recent evidence that H3K4m1 can facilitate H3K36me2/3 deposition in plants (Wu et al., 2026), genome-wide comparisons of these two chromatin pathways under the same stress condition remain scarce, particularly in antiviral contexts. Here we show that ATX1- and SDG8-associated chromatin pathways coordinate distinct rather than largely overlapping antiviral programs during TuMV infection. H3K4m1-associated regulation was predominantly linked to stress signaling, hormone responses, and specialized metabolism, whereas H3K36m3-associated regulation more strongly supported canonical immune activation and antiviral RNA-silencing pathways. These findings indicate that mechanistically connected histone marks can exert surprisingly divergent functions during antiviral defense.

One of the primary findings of this study was that plants lacking ATX1 or SDG8 had varying effects on the different molecular layers investigated. The *sdg8* mutants showed significant alterations at the chromatin and transcriptional levels but had comparatively modest effects on the metabolome. In contrast, *atx1* plants presented weaker effects at the chromatin and transcriptomic levels but substantially stronger metabolic changes, particularly during infection. The comparatively modest molecular effects observed in *atx1* are consistent with previous reports demonstrating partial functional redundancy among arabidopsis H3K4 methyltransferases, including ATX2 and ATXR7, whereas SDG8 acts as the major H3K36 trimethyltransferase (Xu et al., 2008; Li et al., 2015; Oya et al., 2022). Among the most consistent features of the *atx1* phenotype was the reduction of glucosinolate-associated defenses across chromatin, transcriptomic, and metabolomic datasets. Glucosinolates represent a major class of defense compounds in arabidopsis and contribute to resistance against a wide range of pathogens and herbivores (Abdel-Massih et al., 2023). Consistent with previous reports showing increased susceptibility of *atx1* mutants to infection by *Pseudomonas syringae* pv. tomato DC3000 (Alvarez-Venegas et al., 2007), we observed enhanced susceptibility of *atx1* plants to both TuMV and CMV infections (Fig. 2 and Fig. S3). Interestingly, *atx1* plants displayed constitutive activation of stress- and defense-related transcriptional programs before infection (Fig. 1A), yet failed to sustain canonical immune responses once challenged by the virus (Fig. 3D and Fig. 4A). Instead, infection responses became dominated by flavonoid accumulation, glutathione-associated pathways, and detoxification-related metabolism (Fig. 4D and Table S6). Together, these findings support a model in which ATX1 loss promotes a constitutive defense transcriptional activation under basal conditions followed by failure to maintain coordinated immune responses during infection.

Loss-of-function SDG8 plants have been shown to be more susceptible to several bacterial and fungal pathogens (Berr et al., 2010a; Palma et al., 2010; De-La-Peña et al., 2012; Lee et al., 2016; Zhang et al., 2020b). Most of these studies, however, analyzed localized leaf responses rather than systemic infections, making it difficult to evaluate the impact of SDG8 on disease progression and symptom development at the whole-plant level. The tolerance-like phenotype observed here was therefore one of the most intriguing discoveries associated with *sdg8* during systemic viral infections. These plants displayed fewer symptoms than WT plants, despite accumulating similar amounts of virus (Fig. 2). Virus-induced symptoms are commonly attributed to the combined effects of viral pathogenicity factors, resource competition between host and pathogen, and immune-associated damage (Gao and Lozano-Durán, 2025). However, these processes occur in the context of host regulatory networks that may strongly influence symptom severity. Here, the same virus caused markedly different symptom severities in plants that differed primarily in SDG8-dependent chromatin regulation, indicating that symptom development was itself influenced by epigenetic regulation. Reduced accumulation of 21-nt vsiRNAs together with repression of *AGO2* and *RDR1* indicates that antiviral RNA silencing was partially compromised in *sdg8* plants (Fig. 4B and 4C). Consequently, the reduced symptom severity in *sdg8* cannot be directly attributed to enhanced RNAi antiviral resistance; rather, it must involve additional host-regulatory processes. The multi-omics approach used, however, provided some clues on the SDG8-controlled pathways that might be relevant for the observed symptom phenotypes. In addition to prioritizing growth, the mild symptoms observed in *sdg8* despite high viral loads may arise from the downregulation of specific genes and pathways that normally drive symptom development. For example, immune-triggered damage was suppressed in *sdg8*, with programmed cell death, and SA signaling repressed during infection (Fig. 4A). While these mechanisms contribute to pathogen restriction, excessive activation can also promote necrosis, chlorosis, and growth penalties. Their repression in *sdg8* may therefore reduce immune-associated damage and contribute directly to symptom attenuation. The mutant also experienced less disruption of developmental and structural programs during infection, which may contribute to preserving tissue integrity and maintaining plant performance despite high viral loads (Fig. S5C). Together, these changes may reduce the collateral damage normally associated with immune activation and symptom development. However, these transcriptional features alone do not explain how *sdg8* plants maintain reduced symptom severity despite widespread repression of canonical immune pathways. The most compelling explanation instead emerged from the metabolomic analyses.

Despite widespread chromatin and transcriptional repression of pathways associated with specialized metabolism in *sdg8* plants, the corresponding metabolite pools remained largely unchanged relative to WT plants under both mock and infected conditions (Fig. 1, Fig. 3, Fig. 4 and Table S6). This divergence was particularly evident for glucosinolate, camalexin, phenylpropanoid, and flavonoid pathways, which showed chromatin and transcriptional repression but maintained stable metabolite levels. These pathways include some of the most important defense-related metabolites found during pathogen infection (Camargo-Ramírez et al., 2018). Their persistence during infection may therefore contribute to limiting tissue damage independently of changes in viral accumulation, implying that maintenance of metabolic outputs may be more relevant for symptomatology in *sdg8* plants than increases in transcriptional programs. Metabolite pools can be regulated by multiple factors beyond transcription, such as enzyme activity, metabolic flux, transport, compartmentation, and turnover, so transcriptional perturbations do not necessarily lead to changes in metabolite abundance. Indeed, previous studies have reported cases in which transcriptional alterations resulted in relatively stable metabolic outputs, suggesting the existence of mechanisms that preserve metabolic homeostasis (Hildreth et al., 2020). Our findings suggest that *sdg8* plants represent an example of this behavior during viral infection, as certain defense-related metabolic compounds remained unchanged despite reductions in chromatin and transcriptional activity of their respective genes. A notable example involved SA-related pathways. Despite similar levels of free SA in *sdg8* and WT plants under both mock and virus-infected conditions, most genes involved in SA biosynthesis (e.g., *ICS1*) and signaling (e.g., *NPR1*, *PR1*) were slightly downregulated in *sdg8*. On the other hand, we observed elevated expression of two PAL pathway-related genes (Fig. S6A and S6D). The PAL-dependent pathway is recognized as essential for the regulation of numerous processes, such as an alternative SA production, flavonoids, phenolic acids, lignin-related compounds, and cell wall reinforcement (Huang et al., 2010). PAL activity has also been linked to antiviral defense in different crop plants (Yuan et al., 2019; Kavil et al., 2021; Pant et al., 2021; Jiang et al., 2025). In infected *sdg8* plants, both *PAL3* and *PAL4* were induced in relation to WT plants, consistent with the obtained metabolite stability for flavonoids and phenylpropanoids (Fig. 4D and Table S6). To test the impact of this pathway in viral infection outcomes, WT and *sdg8* plants were treated with AIP, a specific PAL inhibitor. PAL inhibition increased symptom severity in both WT and *sdg8* plants, indicating that PAL-dependent metabolism contributes to limiting disease symptoms during TuMV infection (Fig. 5A and 5B). However, the effect was particularly pronounced in *sdg8*, where AIP treatment abolished the low-symptom phenotype despite only minor effects on viral accumulation (Fig. 5). Because AIP treatment strongly increased symptom severity and had only minor effects on viral accumulation, PAL-dependent metabolism appears to contribute mainly to symptom buffering rather than virus restriction. Together, these findings provide functional support for the hypothesis that maintenance of PAL-dependent metabolism contributes to the tolerance-like phenotype of *sdg8* plants and illustrate how metabolite homeostasis can influence disease outcomes independently of canonical immune transcriptional programs.

Together, our results demonstrate that epigenetic regulation influences antiviral responses at multiple biological levels, extending beyond transcriptional control to shape the relationship between gene expression, metabolism, and disease outcome. Although H3K4m1- and H3K36m3-associated pathways are mechanistically connected, they coordinate distinct parts of the antiviral response. Most importantly, the buffering of defense-associated metabolites observed in *sdg8* plants revealed that the maintenance of metabolic outputs can become disconnected from canonical immune transcriptional programs. These findings suggest that chromatin regulation contributes not only to antiviral responses but also to processes that determine symptom development and tolerance during infection. Understanding how plants preserve key metabolic functions despite transcriptional perturbations may therefore provide new opportunities for improving crop performance under viral disease pressure.

## Acknowledgment

Authors would like to thank Francisca de la Iglesia for technical assistance and plant maintenance. We also wish to express our gratitude to Dr. Santiago Elena and his lab members from I2SysBio for their helpful discussions. The computations were partially performed on the HPC cluster Garnatxa at the Institute for Integrative Systems Biology (I2SysBio).

## Author contributions

MB, GM and RL-C designed the research. MB and JC performed experiments. MC-C; GM and RL-C performed the bioinformatics analysis. MB and RL-C wrote the manuscript and all authors revised the article.

## Data availability

The data underlying this article are available in the European Nucleotide Archive at https://www.ebi.ac.uk/ena/ and can be accessed using the number PRJEB130969.

