## Supplemental Figures for "ATX1 and SDG8 coordinate contrasting transcriptome–metabolome responses to RNA virus infection in *Arabidopsis thaliana*"

* Corresponding author: r.correa@csic.es

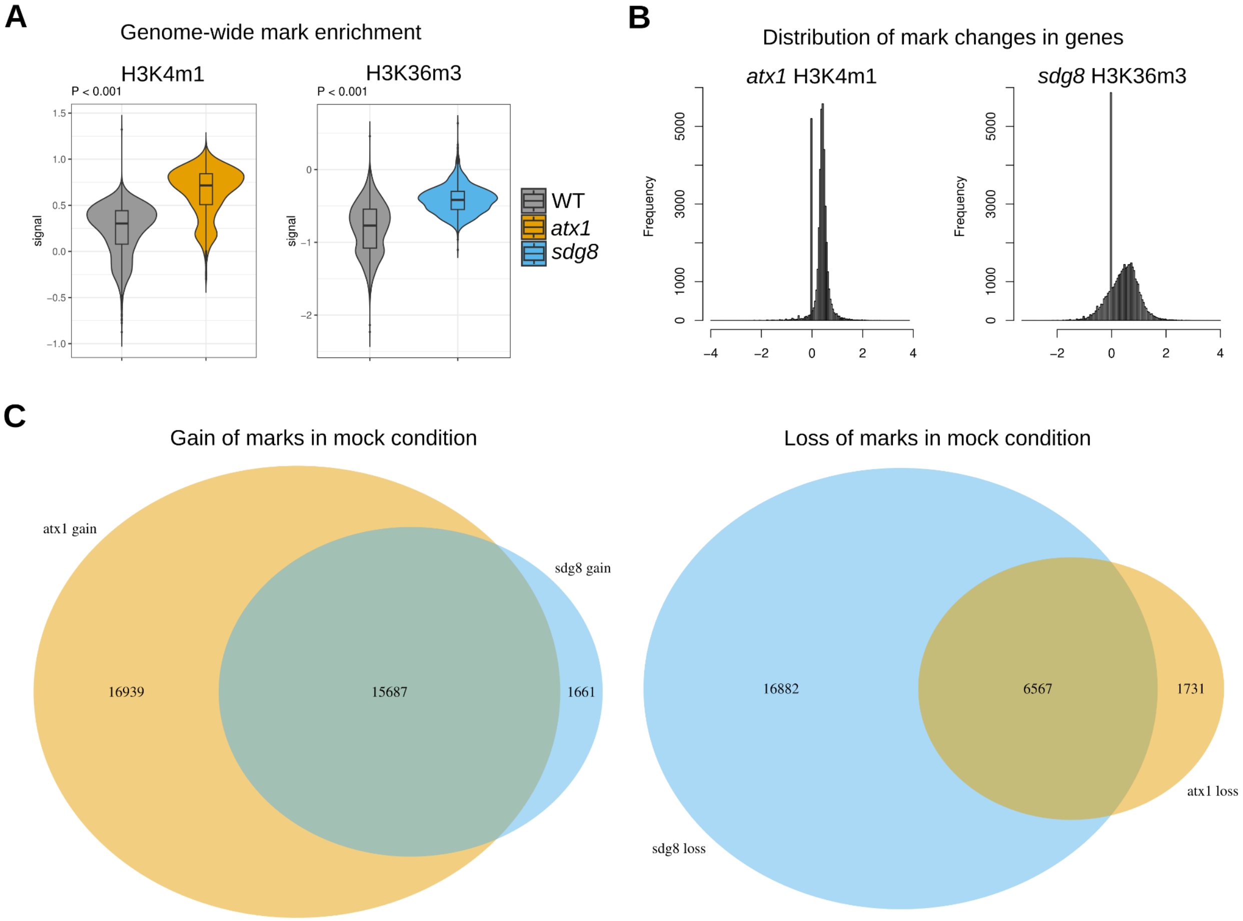


**Figure S1: Global chromatin profiles in mock-grown plants**. **(A)** Genome-wide changes in H3K4m1 and H3K36m3 enrichment in comparison to wild-type (WT) plants under basal conditions. Enrichment profiles were calculated across non-overlapping 50-kb genomic windows. Positive values indicate increased enrichment in mutant plants relative to untreated WT plants, whereas negative values indicate reduced enrichment. **(B)** Distribution of chromatin changes in the mutants relative to WT plants across annotated genes. Positive values indicate increased genic chromatin enrichment in mutant plants relative to mock-treated WT plants, whereas negative values indicate reduced enrichment. **(C)** Venn diagram with the number of genes gaining or losing chromatin methylation in *atx1* and *sdg8* plants.

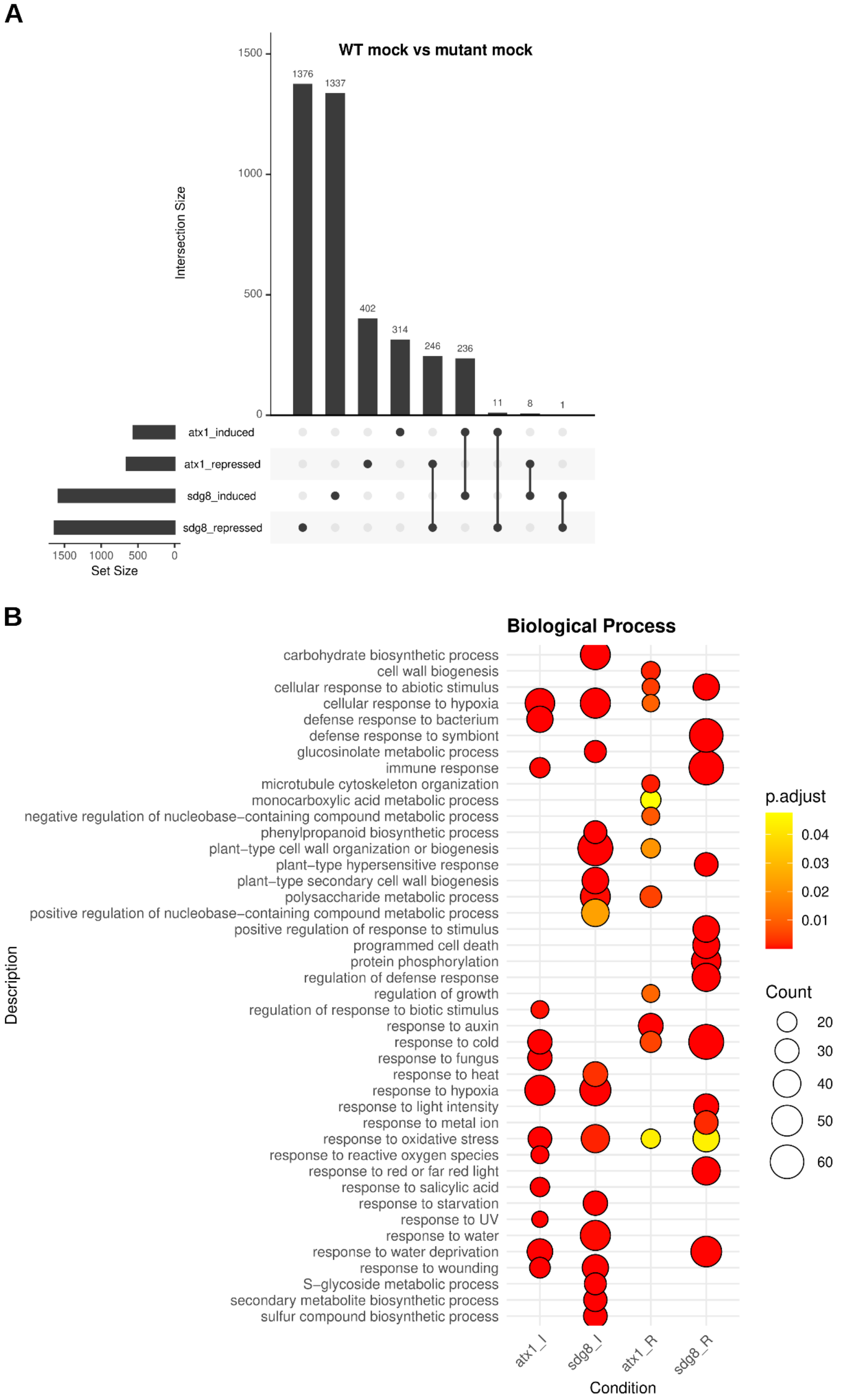


**Figure S2: Transcriptome analyses of mock-grown plants**. **(A)** Upset plot containing all possible intersections between induced and repressed genes in *atx1* and *sdg8* plants in relation to wild-type (WT) plants under mock conditions. **(B)** Gene Ontology (GO) enrichment analysis of genes induced (I) or repressed (R) in the mutants relative to mock WT plants. Circle sizes indicate enrichment magnitude, whereas colors represent adjusted *P* values (p.adjust).

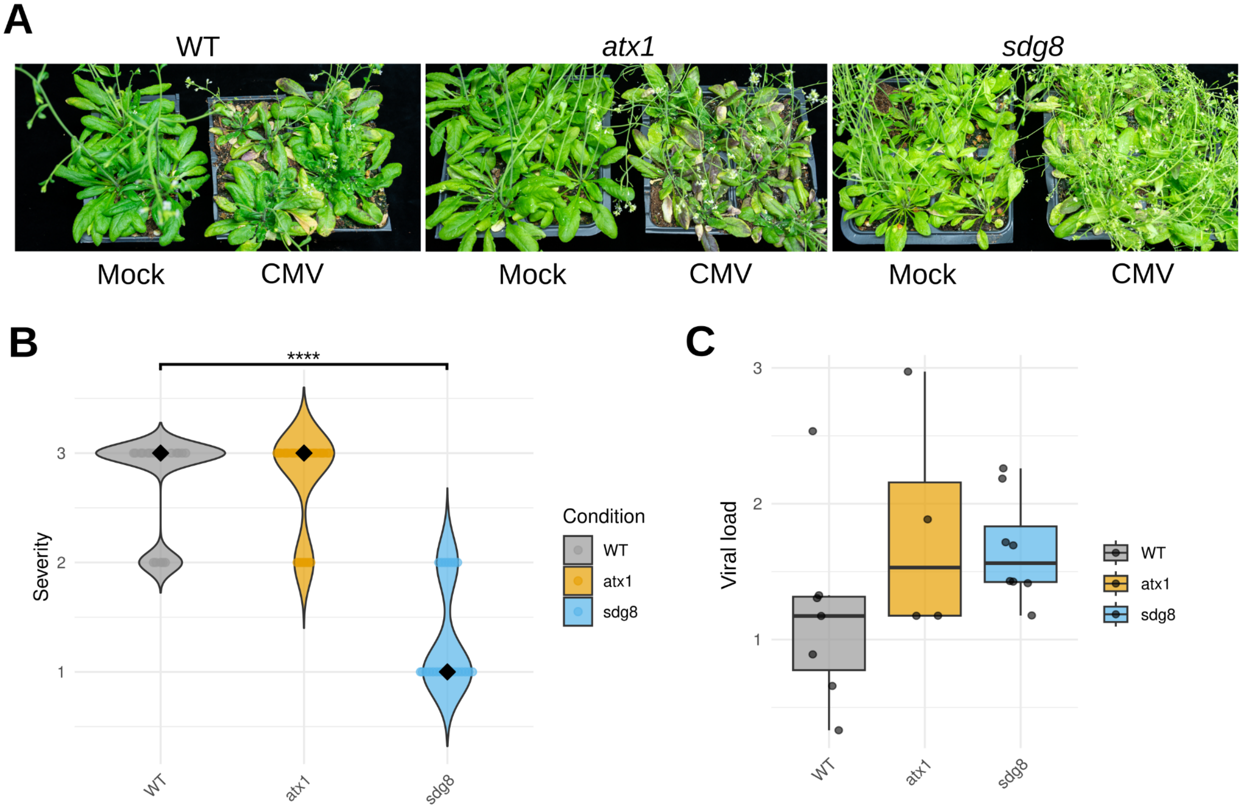


**Figure S3: CMV infection phenotypes and viral accumulation**. **(A)** Representative symptoms observed at 20 days post inoculation (DPI). **(B)** Symptom severity at 20 DPI. The numbers indicate a scale established in the methods, where higher values correspond to more severe symptoms. Pairwise t-test comparisons were performed with BH correction tests; **** $P_{adj} < 0.0001$. **(C)** Viral accumulation measured by relative RT-qPCR at 14 DPI.

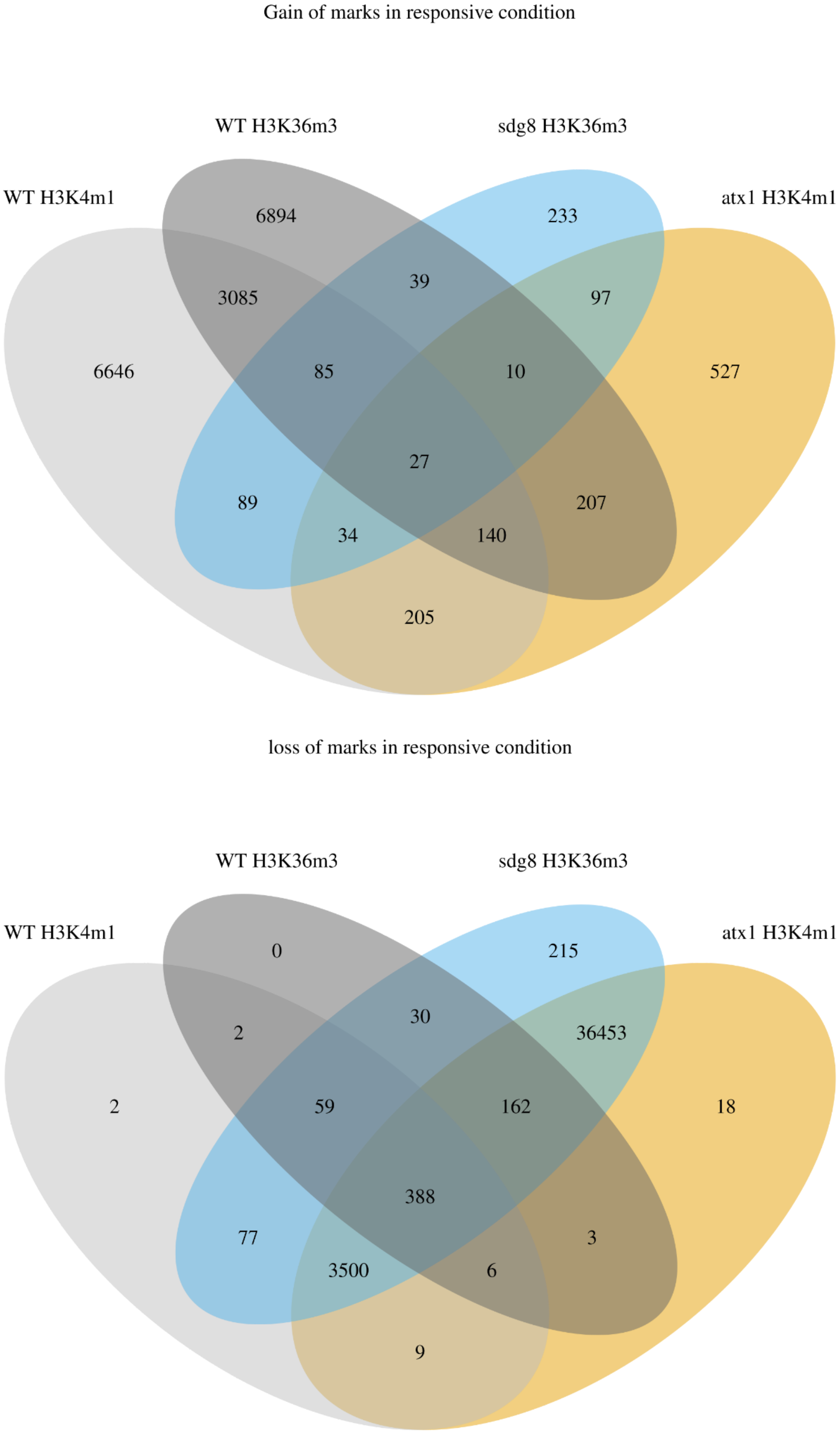


**Figure S4: Additional chromatin analyses of infection-responsive plants**. Venn diagram with the number of genes gaining or losing chromatin methylation in infected wild-type (WT), *atx1*, and *sdg8* plants compared to their respective mock controls.

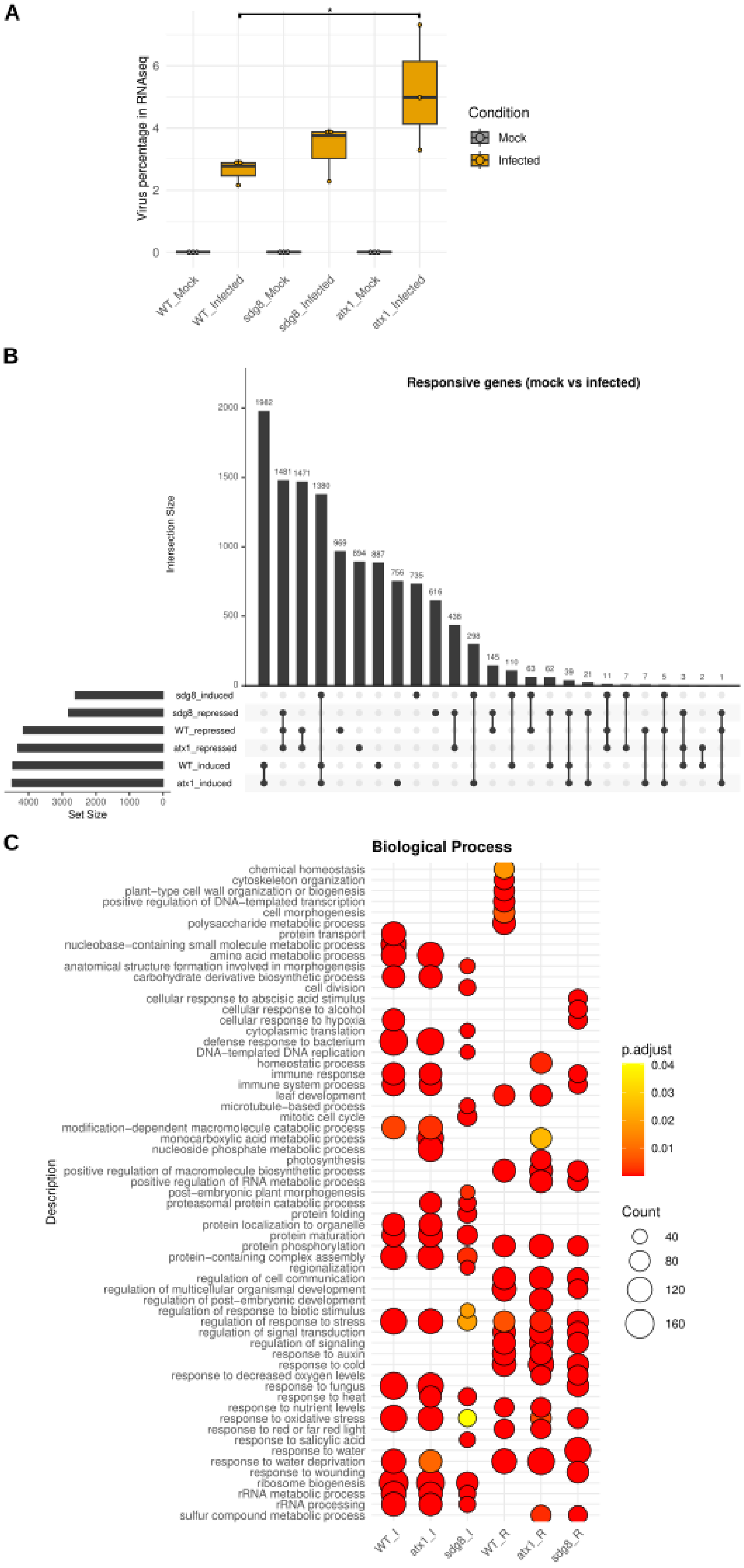

A
Virus percentage in RNAseq
6
4
2
0
*
WT_Mock
WT_Infected
sdg8_Mock
sdg8_Infected
atx1_Mock
atx1_Infected
Condition
Mock
Infected
B
Responsive genes (mock vs infected)
Intersection Size
2000
1500
1000
500
0
1982
1481
1471
1380
969
894
887
756
735
616
438
298
145
110
63
62
39
21
11
7
7
5
3
2
1
sdg8_induced
sdg8_repressed
WT_repressed
atx1_repressed
WT_induced
atx1_induced
4000
3000
2000
1000
0
Set Size
C
Biological Process
Description
chemical homeostasis
cytoskeleton organization
plant−type cell wall organization or biogenesis
positive regulation of DNA−templated transcription
cell morphogenesis
polysaccharide metabolic process
protein transport
nucleobase−containing small molecule metabolic process
amino acid metabolic process
anatomical structure formation involved in morphogenesis
carbohydrate derivative biosynthetic process
cell division
cellular response to abscisic acid stimulus
cellular response to alcohol
cellular response to hypoxia
cytoplasmic translation
defense response to bacterium
DNA−templated DNA replication
homeostatic process
immune response
immune system process
leaf development
microtubule−based process
mitotic cell cycle
modification−dependent macromolecule catabolic process
monocarboxylic acid metabolic process
nucleoside phosphate metabolic process
photosynthesis
positive regulation of macromolecule biosynthetic process
positive regulation of RNA metabolic process
post−embryonic plant morphogenesis
proteasomal protein catabolic process
protein folding
protein localization to organelle
protein maturation
protein phosphorylation
protein−containing complex assembly
regionalization
regulation of cell communication
regulation of multicellular organismal development
regulation of post−embryonic development
regulation of response to biotic stimulus
regulation of response to stress
regulation of signal transduction
regulation of signaling
response to auxin
response to cold
response to decreased oxygen levels
response to fungus
response to heat
response to nutrient levels
response to oxidative stress
response to red or far red light
response to salicylic acid
response to water
response to water deprivation
response to wounding
ribosome biogenesis
rRNA metabolic process
rRNA processing
sulfur compound metabolic process
WT_I
atx1_I
sdg8_I
WT_R
atx1_R
sdg8_R
p.adjust
0.04
0.03
0.02
0.01
Count
40
80
120
160

**Figure S5: Additional transcriptomic analyses of infection-responsive plants**. **(A)** Normalized percentage of RNA-seq TuMV-mapped reads. Pairwise t-test comparisons were performed with BH correction tests. * $P_{adj} < 0.05$ **(B)** Upset plot containing all possible intersections between induced and repressed genes in infected wild-type (WT), *atx1* and *sdg8* plants in relation to their respective mock controls. **(C)** Gene Ontology (GO) enrichment analysis of genes induced (I) or repressed (R) in the infected genotypes relative to their respective mock controls. Circle sizes indicate enrichment magnitude, whereas colors represent adjusted $P$ values (p.adjust).

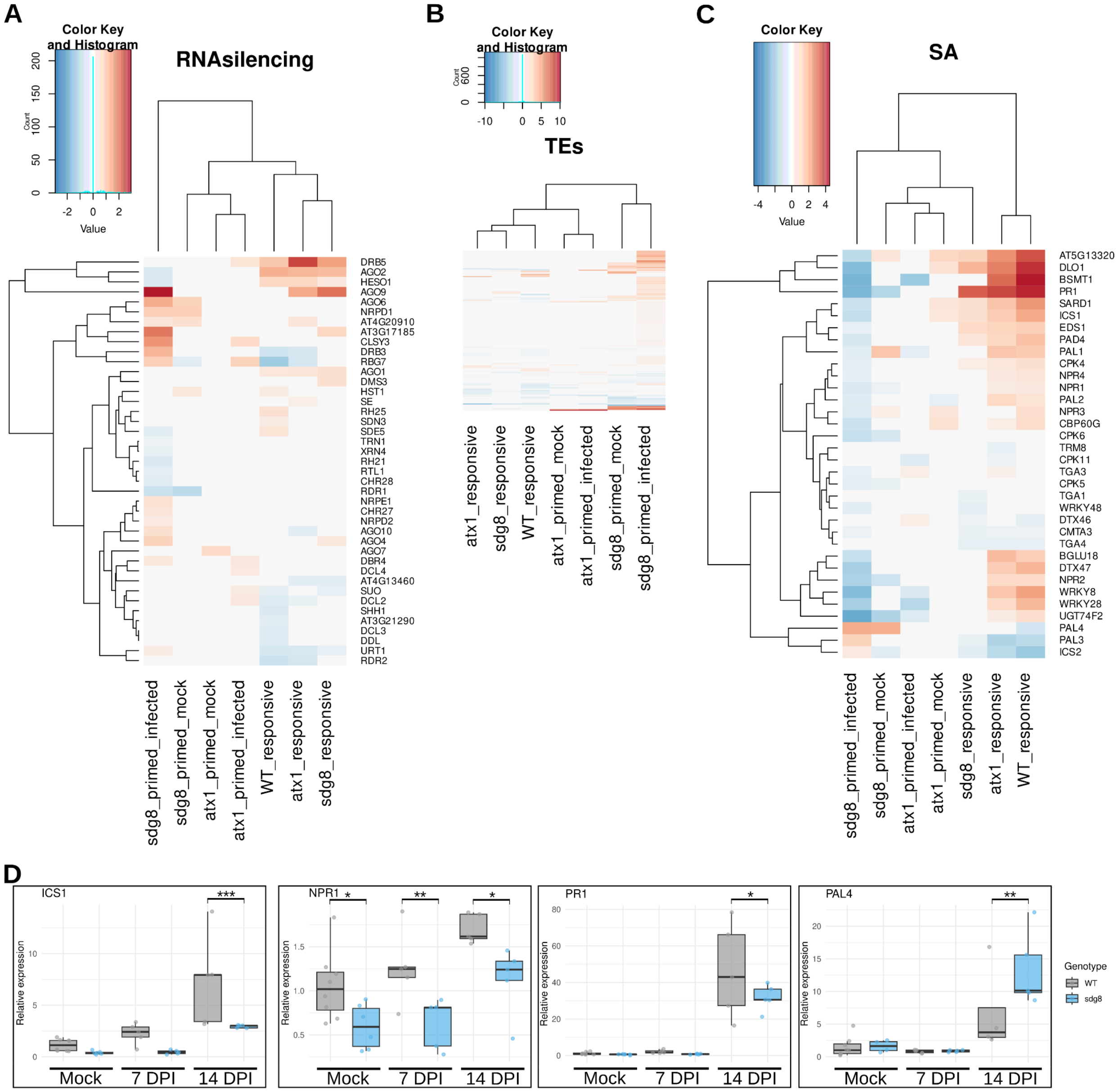


**Figure S6: Expression of selected pathways during infection**. **(A)** Heat map showing $\log_2$ fold changes of selected genes involved in RNA silencing and RNA-directed DNA methylation pathways. **(B)** Heat map showing fold changes of differentially expressed transposable elements (TEs) in the arabidopsis RTD3 annotation. **(C)** Heat map showing $\log_2$ fold changes of selected genes involved in the salicylic acid (SA) pathway. From (A) to (C), the following contrasts were used: "primed mock" (uninfected mutant versus uninfected wild-type (WT), "responsive" (infected vs uninfected), and "primed infected" (infected mutant vs infected WT). **(D)** Relative RT-qPCR analysis of selected genes involved in the SA pathway. Genes were quantified at 7 and 14 days post-inoculation (DPI) (TuMV or mock inoculation). Pairwise t-test comparisons were performed with Bonferroni correction tests: ***$P_{adj} < 0.001$; **$P_{adj} < 0.01$; *$P_{adj} < 0.05$.
